# Temporal characterization of the pea–*Botrytis cinerea* interaction reveals coordinated transcriptional responses associated with plant defense and sugar metabolism

**DOI:** 10.64898/2026.12.04.770011

**Authors:** Lisa Couturier, Caroline Artault, Manon Gmyr, Nathalie Pourtau, Sylvain La Camera, Joan Doidy

**Affiliations:** Université de Poitiers, UMR CNRS 7267, EBI “Ecologie et Biologie des Interactions”, Poitiers, France

**Keywords:** *Pisum sativum*, *Botrytis cinerea;* Plant-pathogen interaction, Plant defense, Reactive oxygen species, Jasmonic acid and salicylic acid, Sugar transport and metabolism

## Abstract

Fungal diseases threaten agricultural productivity and crop quality, particularly under increasingly variable environmental conditions. Pea (*Pisum sativum*) is an important protein-rich legume crop, but its production is affected by numerous pathogens. Among them, grey mould, caused by the necrotrophic fungus *Botrytis cinerea*, is a major disease that can cause substantial yield losses, yet the molecular basis of pea responses to this pathogen remains poorly understood. Elucidating the physiological and molecular mechanisms underlying the pea-*B. cinerea* interaction may help identify candidate processes that could support the development of more resilient pea varieties. Here, we investigated pea-*B. cinerea* interaction using detached leaves inoculated with a fungal culture plug and monitored over seven days post-inoculation. Disease development was characterized by early hydrogen peroxide accumulation, followed by visible necrotic symptoms from and progressive lesion expansion. We then examined the expression of pea defense-related genes and fungal genes associated with virulence. In the host, infection was associated with changes in the expression of genes involved in oxidative stress responses (*PsOXII*), jasmonate-related signaling (*PsOPR1*), phenylpropanoid metabolism (*PsPAL, PsCHS3*), isoflavonoid biosynthesis (*PsIFS, PsIFR*), and pathogenesis-related proteins (*PsPR10, PsDRR230*). Expression of the sugar transporter *PsSTP13.1* and the cell-wall invertase *PsCWINV1.3* also varied during infection, highlighting sugar transport and metabolism as potential components of the host response. In parallel, fungal virulence-associated genes displayed distinct temporal expression profiles. Together, these findings provide a temporal overview of physiological and transcriptional changes associated with the pea-*B. cinerea* interaction and identify candidate defense and sugar-metabolism pathways for further applications in crop protection strategies.

**Highlights:**

- A pea-*B. cinerea* pathosystem was successfully established.
- H₂O₂ accumulation was detected by 2 dpi, followed by necrosis from 3 dpi.
- JA-, SA- and phenylpropanoid-related marker genes responded to infection.
- Infection altered sugar transport, metabolism, and defense gene expression.
- A model is proposed for molecular responses to *B. cinerea* infection.

## 1. Introduction

Improving plant protein production is a major challenge, particularly in the context of increasing crop yield instability. To address this issue, research efforts increasingly focus on protein-rich plant species. Among these, pea (*Pisum sativum*) is particularly noteworthy for its dual importance as a model organism in biological research, dating back to Gregor Mendel’s pioneering genetic studies, and as a major legume crop whose seeds can contain up to 25% protein. Advances in genomics, including the annotation of the pea genome, have further strengthened its potential as a target for genetic improvement aimed at maintaining stable yields under challenging environmental conditions (Kreplak *et al*., 2019; Morin *et al*., 2022b).

In addition to being vulnerable to climate change, pea is susceptible to multiple pathogens, including fungi, bacteria, nematodes and viruses, with more than 25 fungal and other pathogen species reported to affect this crop (Kraft *et al*., 2001). Among these pathogens, *Ascochyta* blight, caused mainly by the biotrophic fungi *Ascochyta pisi, Ascochyta pinodella* and *Mycosphaerella pinodes*, is one of the most extensively studied disease due to its potential to cause substantial losses (Skoglund Linnea G. *et al*., 2011). The second most damaging disease affecting pea crop is grey mould, caused by the necrotrophic fungus *Botrytis cinerea*. Favoured by humid conditions, the disease is characterized by necrotic lesions that may become covered with grey, conidia-bearing fungal growth (Fillinger & Elad, 2016). Grey mould can affect stems, flowers, and pods, leading to severe yield losses through pod abortion and impaired seed filling. Despite its agronomic importance, the molecular mechanisms underlying pea responses to *B. cinerea* remain comparatively poorly characterized.

*Botrytis cinerea* is a necrotrophic fungus belonging to the phylum *Ascomycota* and is able to infect more than 200 host plant species (Fillinger & Elad, 2016). Its infection process involves successive stages of establishment, colonization and lesion expansion, although the timing and progression of these stages depend on the host and environmental conditions. Infection begins when conidia reach the plant surface, germinate and develop structures that facilitate penetration, including germ tubes, appressoria and, under some conditions, “infection cushions” (Bi *et al*., 2023). Following penetration, the fungus establishes an initial infection site through the action of factors that promote host tissue damage and cell death (van Kan, 2006). This early necrotic environment is particularly important for a necrotrophic pathogen, which obtains nutrients from damaged or dead host cells. The capacity to establish and expand this infection site, while overcoming or exploiting host defense responses, therefore contributes to successful colonization (Veloso & van Kan, 2018). Following initial establishment, *B. cinerea* infection progresses towards more extensive tissue necrosis and lesion expansion. This intermediate phase is associated with increasing fungal growth and the spread of necrosis beyond the initial infection site (Eizner *et al*., 2017). During the later stages of infection, fungal mycelium proliferates within necrotic tissues, while hyphae extend into surrounding tissue, contributing to further lesion development. Reactive oxygen species (ROS) are involved in this interaction on both sides: plants can generate ROS as part of their early defense response, whereas *B. cinerea* possesses mechanisms that help it cope with oxidative stress and modulate the host oxidative environment (Fillinger & Elad, 2016). The balance between host ROS production and fungal ROS detoxification may therefore influence the outcome of infection. The accumulation of ROS is a well-established component of plant responses to pathogen attack (Torres *et al*., 2006). In addition to their direct effects on cellular components, ROS act as signaling molecules that regulate defense-associated processes and can contribute to programmed cell death. In some plant–pathogen interactions, rapid and localized ROS accumulation is associated with the hypersensitive response (HR), which can restrict pathogen spread. However, the consequences of ROS accumulation and host cell death depend on the lifestyle of the pathogen. In interactions with necrotrophs such as *B. cinerea*, cell death may also provide favorable conditions for pathogen development (Govrin & Levine, 2000).

Phytohormones also play major roles in regulating plant defenses (Robert-Seilaniantz *et al*., 2011). Jasmonic acid (JA)-dependent signaling is commonly associated with responses to necrotrophic pathogens and herbivorous insects. Consistent with this role, exogenous application of JA can enhance resistance to some necrotrophic fungi, whereas impairment of the JA signaling increase susceptibility. Salicylic acid (SA) signaling is more commonly associated with defense against biotrophic and hemibiotrophic pathogens, and interactions between SA- and JA-dependent pathways can influence the outcome of infection (Zhang *et al*., 2017). JA-associated responses can also influence the expression of defense proteins and the production of secondary metabolites, including flavonoids and other phenylpropanoid-derived compounds (Shan *et al*., 2009). Isoflavonoids, a class of phenylpropanoid-derived metabolites particularly prominent in legumes, have diverse biological functions and may contribute to plant protection under biotic stress (Yang & Wang, 2024). In soybean, silencing members of the *GmIFS* and *GmCHR* gene families reduces resistance to *Phytophthora sojae* (Graham *et al*., 2007). In *Petunia,* wounding induces the expression of chalcone synthase (*CHS*) alongside activation of JA-associated responses (Tamari *et al*., 1995). Conversely, attempted penetration of onion cells by *Botrytis allii* has been associated with suppression of flavonoid biosynthesis (McLusky *et al*., 1999). Together, these findings indicate that the regulation of phenylpropanoid and flavonoid metabolism may be an important component of plant responses to pathogen attack, although the contribution of individual pathways depends on the host–pathogen interaction.

Beyond hormonal signaling and secondary metabolism, sugar transport and allocation can influence plant-pathogen interactions. Fungi and oomycetes depend on host-derived nutrients to support their growth, and the availability of apoplastic hexoses can affect their development (Chen *et al*., 2024). Sugars also act as signaling molecules and may influence plant defense and pathogen responses (Morkunas & Ratajczak, 2014). Accordingly, changes in sugar uptake, export and metabolism can affect the distribution of carbon between host cells and the apoplast, with potential consequences for disease development. Sugar Transport Proteins (STP) mediate hexose uptake into plant cells and may therefore contribute to the regulation of sugar availability during infection (Liu *et al*., 2022). In *Arabidopsis*, overexpression of *AtSTP13* enhances resistance to *B. cinerea* (Lemonnier *et al*., 2014). Similarly, the grapevine hexose transporter *VvHT5* can complement the susceptibility phenotype of an *Arabidopsis stp13*-deficient background (Monnereau *et al*., 2025). In contrast, expression of the wheat gene *TaSTP6* in *Arabidopsis* induces higher susceptibility to powdery mildew (Huai *et al*., 2019). In legumes, transient expression of the *Medicago truncatula* hexose transporter gene *MtSTP13.1* in pea leaves induced PR and isoflavonoid pathway genes and enhanced powdery mildew resistance (Gupta *et al*., 2021).

Sugar export can also affect pathogen nutrition. SWEET (Sugars Will Eventually be Exported Transporters) proteins facilitate sugar efflux across cellular membranes and can contribute to pathogen access to host-derived carbon (Chen *et al*., 2024). In *Arabidopsis, AtSWEET4* knockout reduces susceptibility to *B. cinerea* (Chong *et al*., 2014). In rice, *Xanthomonas oryzae* induces the expression of SWEET genes, promoting sucrose release from host cells, whereas silencing *OsSWEET11* has been associated with resistance to *X. oryzae* and *Erysiphe pisi* (Chen *et al*., 2010). Changes in sugar transporter expression has been reported during *Fusarium oxysporum* infection in soybean and chickpea (Lanubile *et al*., 2015; Yadav *et al*., 2023). In chickpea, several SWEET genes were differentially regulated in resistant and susceptible genotypes, highlighting the complexity of sugar transport in legume–pathogen interactions. In addition to membrane transport, cell wall invertases can influence apoplastic sugar availability by hydrolyzing sucrose into glucose and fructose. Thus, the coordinated regulation of sugar transport and metabolism represents a potential link between carbon allocation and plant defense (Veillet *et al*., 2017). Together, these studies highlight the importance of sugar partitioning in plant defense and its potential for crop improvement.

Our current understanding of pea responses to pathogens, especially the physiological and molecular mechanisms underlying its interactions with fungal pathogens, remains limited. DeepSuperSAGE was employed to investigate the transcriptional response of *P. sativum* to *Didymella pinodes*, one of the fungal agents of *Ascochyta* blight (Fondevilla *et al*., 2014). Their findings implicated phytohormones-associated responses, including ethylene, ABA, and indole-3-acetic acid, as well as genes associated with flavonoid metabolism, ROS accumulation, and phytoalexin production. In the pea-powdery mildew pathosystem, ROS accumulation, including hydrogen peroxide (H₂O₂), has also been implicated in signaling associated with activation of the phenylpropanoid pathway (Patel *et al*., 2017). Studies of the necrotrophic fungi *Peyronellaea pinodes* and *D. pinodella* showed a strong upregulation of several defense-related genes, including *PsCHS3* (Chalcone Synthase), *PsOXII* (*Peroxidase*), *PsAPX* (*Ascorbate Peroxidase*) and *PsOPR1* (*12-oxophytodienoate reductase*), supporting the involvement of multiple defense-associated processes in pea responses to fungal infections (Joshi *et al*., 2022).

Evidence also suggests that sugar metabolism is altered during pea–pathogen interactions. An early study reported increases apoplastic sucrose and glucose concentrations increased in pea leaves infected with powdery mildew (Aked & Hall, 1993). More recently, investigating of pea infection by *Fusarium solani* suggested that the pathogen may manipulate sugar metabolism (Williamson-Benavides *et al*., 2020). In a susceptible pea genotype, infection was associated with increased expression of several genes involved in sugar transport and metabolism, including genes encoding the monosaccharide transporters *STP13* and *ERD6-like*, the sucrose transporter *SUC3* and a *SWEET2-*like bidirectional transporter. Nevertheless, the extent to which sugar transport and metabolism contribute to pea responses to fungal pathogens remains unclear.

In this study, we investigated the interaction between *P. sativum* and the necrotrophic pathogen *B. cinerea* by establishing a reproducible infection assay on detached leaves. This pathosystem provides a better understanding of the pea-*Botrytis* interaction and the regulation of key plant defense pathways. Our results show that *B. cinerea* initially encounters host defense responses, but successfully colonizes pea tissues. Infection is associated with an early oxidative burst, activation of isoflavonoid- and jasmonate-related defense pathways, and increased expression of the sugar transporter gene *PsSTP13.1* during symptom development. Altogether, these results contribute to a deeper understanding of plant-pathogen interactions and may help the development of strategies to enhance pea crop resistance to fungal threats.

## 2. Materials and methods

### 2.1. Plant materials and growth conditions

Seeds of the pea (*Pisum sativum* L.) genotype var. KAYANNE (KWS) were pre-germinated for 3 days at 22°C in the dark. Germinated seeds were transferred to pots containing an autoclaved compost/vermiculite mixture (3:1, v/v). Plants were grown in a controlled-environment chamber under a 16-h light period at 22°C and an 8-h dark period at 18°C, with a relative humidity of 60%. After 20 days of culture, leaves from different stem nodes were collected for the infection experiments, while excluding those from the first and last nodes (**Fig. S1**).

### 2.2. Culture of *B. cinerea* and infection procedure

*Botrytis cinerea* B05.10 strain (Staats & van Kan, 2012) was cultivated on potato dextrose agar (PDA, Difco) plates under a 16-h light/ 8-h dark photoperiod at 22°C. For inoculation, pea leaves were placed on trays lined with water-saturated paper towels. A16-mm diameter PDA plug colonized by *B. cinerea* was placed on the abaxial leaf surface, whereas control leaves were mock-inoculated with sterile PDA plugs of the same diameter. The inoculated leaves were maintained under low-light conditions and high humidity for 1–7 days post-inoculation (dpi). Humidity was maintained by covering the trays with lids sprayed with water (**Fig. S1**).

### 2.3. Histochemical staining assays

#### 2.3.1. DAB staining

A DAB (3,3′-diaminobenzidine) solution was prepared at a concentration of 1 mg mL⁻¹ in HCl-containing solution. Stipules were removed from beneath the inoculation plugs and incubated in the DAB solution for 4 h in the dark with constant agitation. The DAB solution was then removed, and the tissues were bleached by heating them in a water bath in a mixture of 96% ethanol, acetic acid, and glycerol (3:1:1, v/v/v) until the background coloration had disappeared. Subsequently, the samples were stored overnight at 4°C in the dark prior microscopic observation.

#### 2.3.2. Trypan blue staining

Following adaptations of previously described method (Fernández-Bautista *et al*., 2016), a staining solution was prepared by dissolving 50 mg of trypan blue, in 5 mL glycerol, 5 mL phenol, 5 mL lactic acid (85% w/w), 5mL distilled water and 40 mL 96% ethanol. Stipules were boiled in the staining solution for 2 min and then incubated for 10 min with agitation The tissues were subsequently cleared using a boiling chloral hydrate solution (2.5 g mL⁻¹).

### 2.4. RNA extraction and reverse transcription-quantitative PCR (RT–qPCR)

Whole pea leaves collected during the time-course experiments were frozen in liquid nitrogen prior to grinding. Total RNA extraction was performed as described by (Morin *et al*., 2023). Briefly, RNA was extracted from 100 mg of leaf powder using a CTAB-based method. RNA samples were subsequently washed with 80% ethanol and further purified using the RNeasy Mini Kit (Qiagen), followed by DNase I treatment (Sigma-Aldrich). RNA samples (1 μg) were subjected to agarose gel electrophoresis to assess RNA integrity and purity. The RNA was then reverse-transcribed into cDNA using M-MLV Reverse Transcriptase (Promega). Real-time quantitative PCR was performed using GoTaq qPCR Master Mix (Promega), and amplification data were acquired with a LightCycler 480 system (Roche). The thermal cycling program consisted of an initial denaturation step at 95°C for 2 min, followed by 40 cycles of 95°C for 15 s and 60°C for 1 min. For *P. sativum* gene expression analysis, transcript levels were normalized to the Ct (cycle threshold) value of the reference gene *PsTFIIA* (*Psat5g118600*), previously identified as a stable reference gene (Die et al., 2009; Kodjovi et al., 2025). For *B. cinerea*, target gene expression levels were normalized to *BcUBQ* (*Bcin11g03430*). Relative transcript abundance was calculated using the 2^−ΔCt method (Schmittgen & Livak, 2008). Primer sequences were either designed using SnapGene software or obtained from the literature. All primer pairs were validated for specificity and exhibited amplification efficiencies greater than 90%. All primers are listed in Table S1.

### 2.5. Statistical and computer-assisted analyses

Statistical analyses were performed using Rstudio ver. 2025.9.0.387 (https://www.R-project.org/). Differences among groups were assessed using the Kruskal–Wallis test followed by Dunn’s post hoc test with adjustment for multiple comparisons. Disease areas were calculated using ImageJ software 1.54f (http://imagej.org).

## 3. Results

### 3.1. Establishment of the pea-*Botrytis cinerea* pathosystem

To characterize the interaction between *P. sativum* and *B. cinerea*, detached pea leaves were inoculated with fungal plugs and monitored over a time-course of 1-7 days post-inoculation (dpi). Visible symptoms first appeared at 3 dpi when grey mould began to spread from the *B. cinerea*-colonized PDA plug onto the surrounding leaf tissue (**Fig. 1a**). By 7 dpi, the infection symptoms extended to the second stipules and the tendrils (data not shown). Quantification of the necrotic area confirmed the visual observations (**Fig. 2**). No visible lesions were detected before 3 dpi, when the mean necrotic area reach 0.78 cm^2^. Lesion expansion was limited between 3 and 4 dpi, followed by a marked increase to 2.75 cm^2^ at 7 dpi, consistent with progressive disease development.

**Figure 1.**
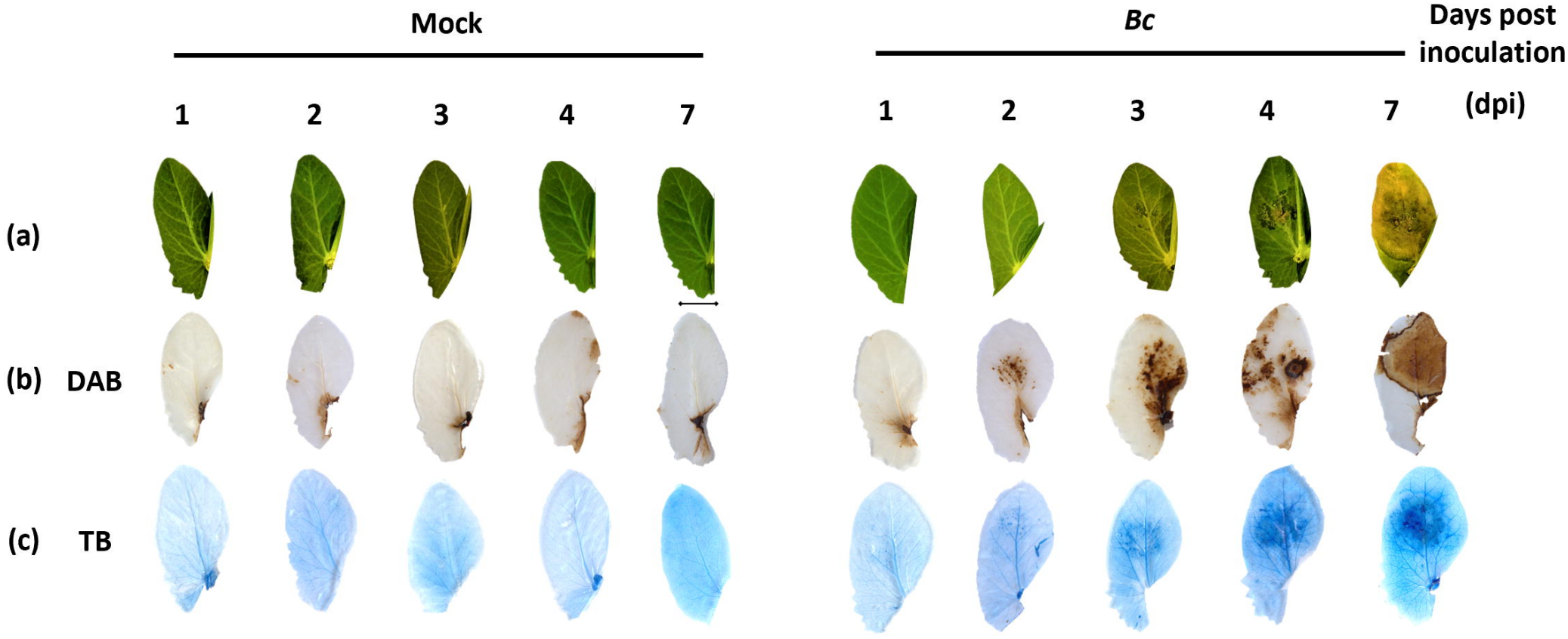
Disease symptoms and cytological changes in pea leaves following *B. cinerea* infection. (a) Symptoms on pea leaf stipules inoculated with B. cinerea-colonized PDA plugs (Bc) and mock-inoculated controls (Mock), from 1 to 7 days post-inoculation (dpi). (b) DAB staining of mock- and *B. cinerea*-inoculated leaves. Dark brown coloration indicates hydrogen peroxide (H₂O₂) accumulation. (c) Trypan blue (TB) staining of mock- and *B. cinerea*-inoculated leaves. Blue coloration indicates dead plant and fungal cells. Scale bar = 1 cm.

**Figure 2.**
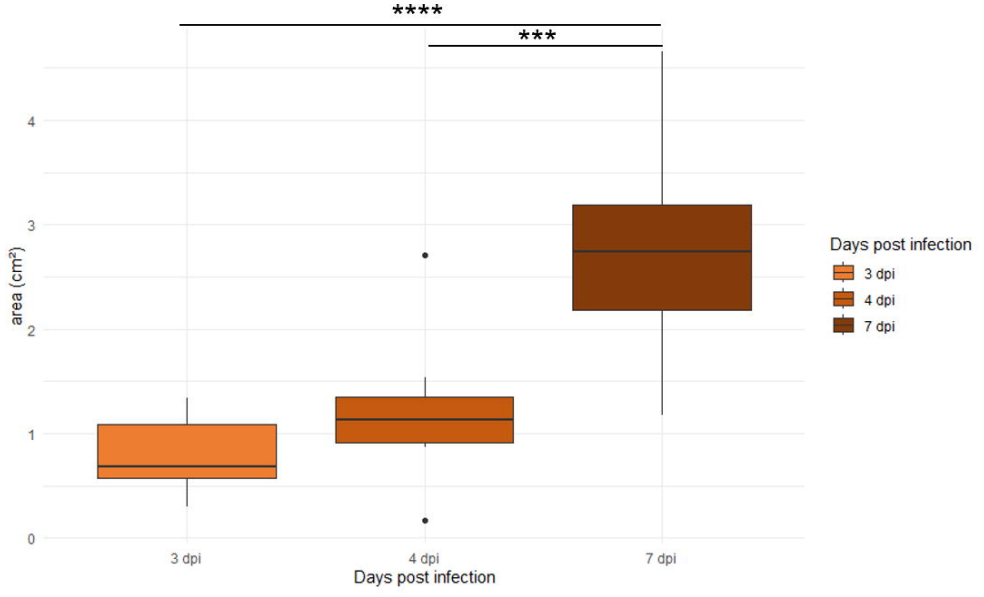
Quantification of lesions induced by *B. cinerea* infection. Lesion areas on pea stipules were measured (cm²) by image analysis using ImageJ software. Data are means (± SE) of five leaves per time point from three independent experiments, sampled between 3- and 7-days post-inoculation (dpi). Asterisks indicate statistically significant differences (Kruskal–Wallis test: \*\*\**p* < 0.001; \*\*\*\**p* < 0.0001).

To investigate the oxidative response of pea tissues during infection, leaves were subjected to DAB staining. The formation of a brown precipitate resulting from DAB oxidation in the presence of hydrogen peroxide (H_2_O_2_), was first detected around the inoculation site at 2 dpi (**Fig. 1b**), preceding the appearance of visible necrosis. The intensity and extent of staining increased over the infection time course, with the strongest staining observed at 7 dpi. At this stage, the accumulation of H₂O₂ coincided with visible chlorosis (**Fig. 1a**), although a contribution from leaf senescence cannot be excluded.

Trypan blue staining was used to examine fungal colonization and changes in host tissue integrity during infection (**Fig. 1c**). Fungal structures were detectable within the inoculated tissues as early as 1–2 dpi, before visible symptoms developed on the leaf surface (**Fig. 1a**, **Fig. S2**). At 3 dpi, stained dead plant cells were also observed. From 4 to 7 dpi, infected leaves exhibited more extensive and dense fungal structures than the earlier stages of the infection.

Together, these observations support a temporal sequence of events during the pea–*B. cinerea* interaction under the conditions tested: early fungal colonization was detectable before visible symptoms; H₂O₂ accumulation was observed from 2 dpi; and visible necrosis and subsequent lesion expansion became apparent from 3 dpi onward. The combined observations confirm the establishment of a reproducible pathosystem using pea cv. KAYANNE and *B. cinerea* strain B05.10.

### 3.2. Transcriptional responses of defense-related genes in pea leaves following infection

Plant defense against pathogens involves multiple responses, including ROS metabolism, phytohormone signaling and the expression of pathogenesis-related (PR) genes. To gain insight into the molecular mechanisms underlying the pea response to *B. cinerea* infection, we analyzed the expression of selected genes associated with these processes.

Given the early accumulation of H₂O₂ detected by DAB staining, we analyzed the expression of *PsAPX* and *PsOXII*, encoding an ascorbate peroxidase and a peroxidase respectively (Fondevilla *et al*., 2011, 2014). *PsOXII* expression was consistently higher in infected leaves than in non-inoculated controls from 1 to 4 dpi, although the difference was statistically significant only at 2 dpi, when expression reached approximately three times the control level (**Fig. 3a**). This increase coincided with the first detection of DAB staining at the inoculation site (**Fig. 1b**). At 2 dpi, *PsAPX* expression also showed an upward trend in infected leaves, although this difference was not statistically significant. Following this early response, expression decreased between 2 and 4 dpi, as infection progressed. By contrast, both genes showed increased expression at 7 dpi in non-inoculated controls, potentially reflecting physiological changes associated with the ageing of detached leaves.

**Figure 3.**
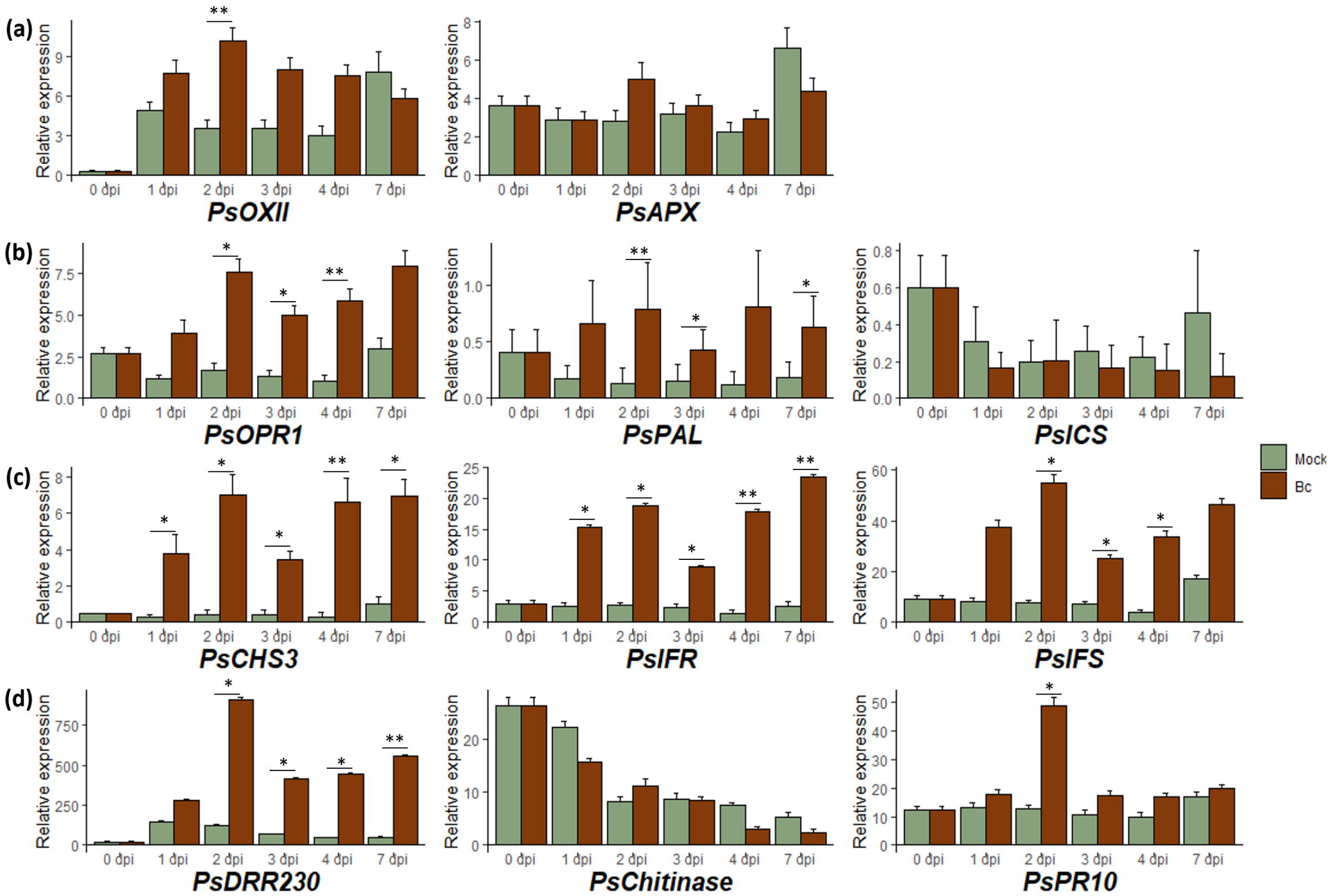
Expression profiles of pea genes involved in plant defense during *B. cinerea* infection. (a) Oxidative stress-related genes: *PsOXII* and *PsAPX*; (b) jasmonic acid- and salicylic acid-related genes: *PsOPR1, PsPAL* and *PsICS*, respectively; (c) isoflavonoid biosynthetic genes: *PsCHS3, PsIFR* and *PsIFS*; and (d) pathogenesis-related genes: *PsDDR230, PsPR10* and *PsChitinase*. Relative gene expression levels in leaves inoculated with *B. cinerea*-colonized PDA plugs (Bc) were compared with those in mock-inoculated controls (Mock) from 1 to 7 days post-inoculation (dpi). Data are means (± SE) of four independent experiments. Asterisks indicate significant differences between Mock and Bc (Kruskal–Wallis test: \**p* < 0.05; \*\**p* < 0.01).

Regarding phytohormone-related responses, *PsOPR1*, encoding 12-oxophytodienoate reductase involved in JA biosynthesis, was significantly upregulated in infected leaves from 2 to 4 dpi (**Fig. 3b**). In contrast, *PsICS*, encoding isochorismate synthase, an enzyme involved in the SA biosynthetic pathway, showed no significant difference in expression between infected and control leaves. *PsPAL*, encoding phenylalanine ammonia-lyase, which may also contribute to SA biosynthesis, was significantly upregulated at 2, 3 and 7 dpi.

Three additional genes associated with phenylpropanoid and isoflavonoid metabolism, *PsCHS3*, encoding chalcone synthase, *PsIFR*, encoding isoflavone reductase, and *PsIFS*, encoding isoflavone synthase, were analyzed (**Fig. 3c**). *PsCHS3* and *PsIFR* were significantly induced from 1 dpi, and *PsIFS* was significantly upregulated from 2 dpi. Their expression remained elevated throughout the infection time course, reaching 7.21-, 9.00- and 2.74-fold the respective control levels for *PsCHS3, PsIFR* and *PsIFS* at 7 dpi.

Finally, the expression profiles of some *PR*-related genes differed following infection (**Fig. 3d**). *PsDRR230*, encoding a disease resistance response protein, was significantly upregulated at 2 dpi and displayed sustained upregulation throughout the subsequent time points compared with the control, whereas *PsPR10*, encoding a pathogenesis-related protein 10, exhibited a transient peak of expression at 2 dpi. No significant difference in the expression of *PsChitinase*, which encodes a putative chitinase, was detected between infected and non-inoculated leaves.

Overall, these expression profiles indicate that pea infection by *B. cinerea* is associated with transcriptional changes in genes involved in JA biosynthesis, phenylpropanoid and isoflavonoid metabolism, and PR-related responses.

### 3.3. Transcriptional responses of genes associated with sugar transport and metabolism

Because carbon allocation and sugar availability can influence plant–pathogen interactions, we investigated the expression of genes encoding sugar transporters and cell wall invertases. In *Arabidopsis*, the hexose transporter AtSTP13 and the cell wall invertase AtCWINV1 have been implicated in the modulation of apoplastic sugar availability during responses to *B. cinerea* (Lemonnier *et al*., 2014; Veillet *et al*., 2016). We therefore examined the expression of *PsSTP13.1*, the closest homolog of *AtSTP13* (Doidy *et al*., 2019), together with selected genes associated with sucrose transport and cleavage.

*PsSTP13.1* expression increased markedly following infection, with an initial peak at 2 dpi reaching approximately 4-fold the level measured in non-inoculated controls. Expression remained elevated from 3 to 7 dpi, with a pronounced second peak at 7 dpi, when transcript abundance reached 11.68-fold the control level (**Fig. 4**).

**Figure 4.**
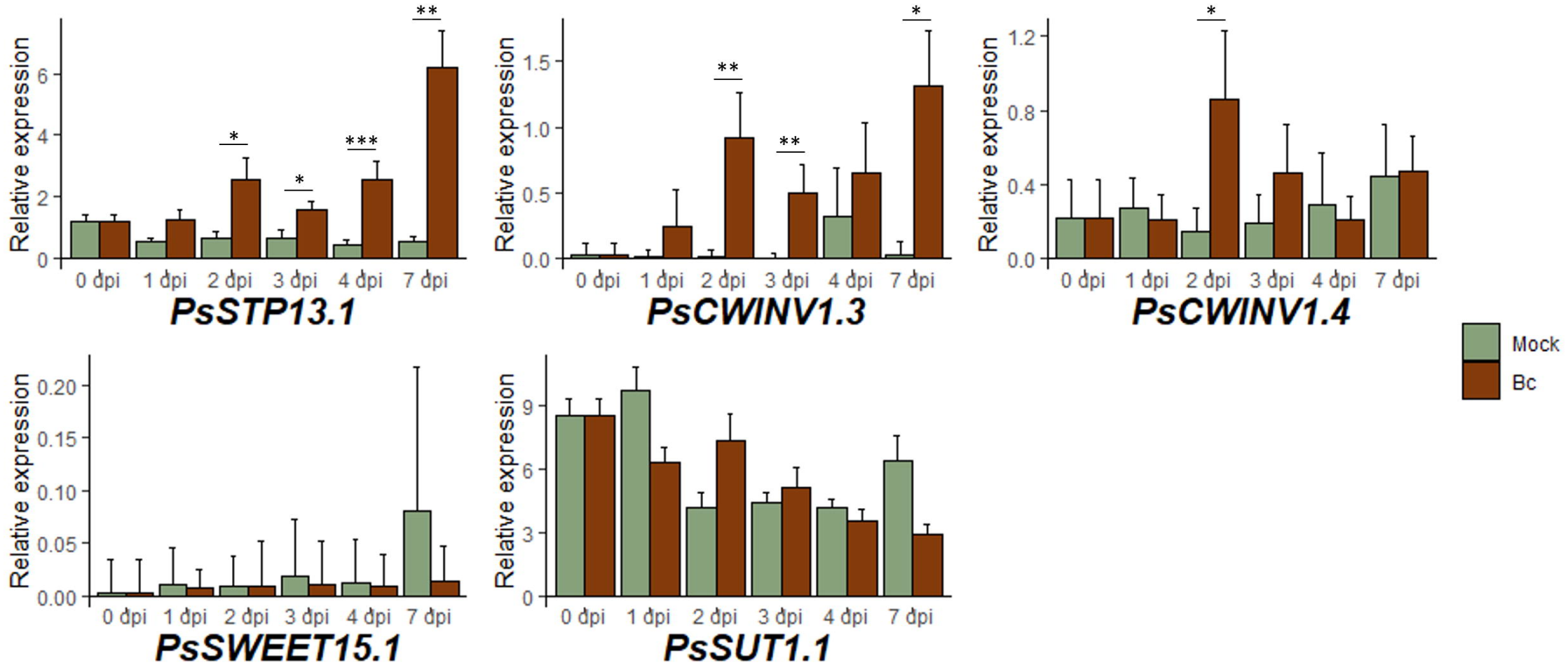
Expression profiles of pea genes involved in sugar transport and metabolism during *B. cinerea* infection. Relative expression levels of *PsSTP13.1, PsCWINV1.3, PsCWINV1.4, PsSWEET15.1* and *PsSUT1.1* in leaves inoculated with *B. cinerea*-colonized PDA plugs (Bc) compared with mock-inoculated controls (Mock), from 1 to 7 days post-inoculation (dpi). Data are means (± SE) of four independent experiments. Asterisks indicate significant differences between Mock and Bc (Kruskal–Wallis test: \**p* < 0.05; \*\**p* < 0.01; \*\*\**p* < 0.001).

Among the five pea genes encoding cell wall invertases belonging to the CWINV1 clade (Morin *et al*., 2022a), *PsCWINV1.3* and *PsCWINV1.4* were identified as close homologs of *AtCWINV1*. In our conditions, only *PsCWINV1.3* exhibited an expression profile closely resembling that of *PsSTP13.1*, with marked induction peaks observed at both 2 and 7 dpi (**Fig. 4**). This temporal correspondence suggests coordinated transcriptional regulation of these two genes during infection.

We also examined *PsSWEET15.1*, encoding a member of the SWEET sugar transporter family, and *PsSUT1.1*, encoding a sucrose transporter. Neither gene showed a significant difference in expression between infected and non-inoculated leaves over the time course (**Fig. 4**). These results highlight distinct expression patterns among the sugar transport and metabolism genes examined during the pea–*B. cinerea* interaction.

### 3.4. Temporal expression profiles of *B. cinerea* virulence-associated genes

To determine whether the observed host transcriptional responses were associated with the deployment of fungal infection strategies, we analyzed the expression profiles of nine *B. cinerea* genes encoding known virulence factors involved in fungal development, cell wall degradation, phytotoxicity and oxidative stress responses (**Fig. 5**).

**Figure 5.**
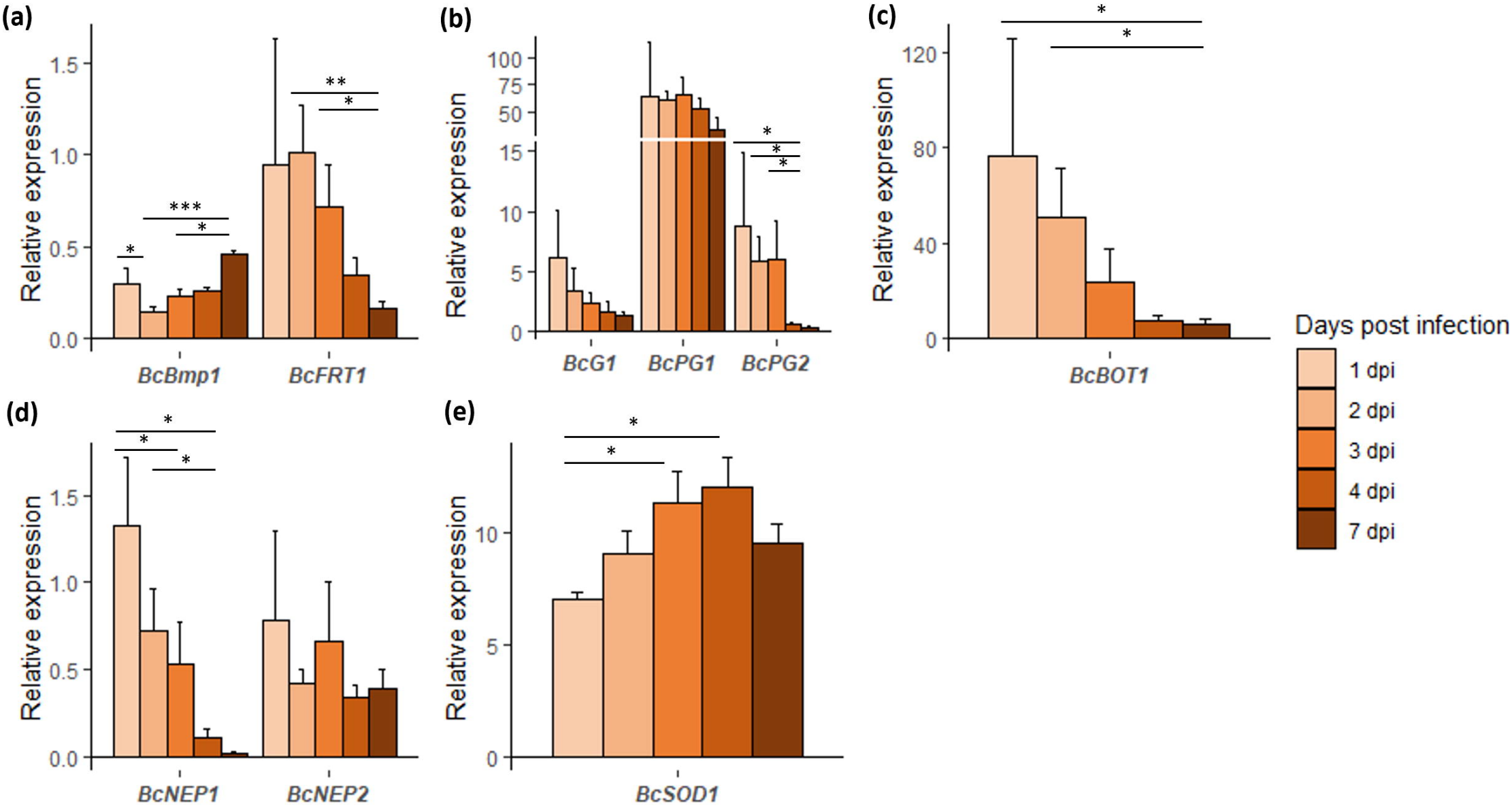
Expression profiles of *B. cinerea* genes associated with virulence and oxidative stress responses during infection. Relative expression levels of *BcBmp1, BcBOT1, BcFRT1, BcG1, BcNEP1, BcNEP2, BcPG1, BcPG2* and *BcSOD1* in leaves inoculated with *B. cinerea*-colonized PDA plugs (Bc) compared with mock-inoculated controls (Mock), from 1 to 7 days post-inoculation (dpi). Data are means (± SE) of four independent experiments. Asterisks indicate significant differences between the indicated samples (Kruskal–Wallis test: \**p* < 0.05; \*\**p* < 0.01; \*\*\**p* < 0.001).

We first examined two genes associated with early fungal development: *BcBmp1*, encoding a Mitogen-Activated Protein Kinase (Schamber *et al*., 2010) and *BcFRT1*, encoding a Fructose Transporter (Doehlemann *et al*., 2005). *BcBmp1* expression was significantly higher at 1 dpi, followed by a decline and a subsequent increase at 7 dpi. *BcFRT1* also showed high expression during the early stages of infection, followed by a progressive decrease until 7 dpi. These early expression profiles coincided with the detection of fungal structures by trypan blue staining at 1–2 dpi, consistent with the establishment of fungal colonization during the initial stages of infection. As cell wall degradation contributes to fungal colonization of host tissues, we next analyzed *BcPG1* and *BcPG2*, encoding endopolygalacturonases involved in pectin degradation (Poinssot *et al*., 2003), and *BcG1*, encoding a xylanase involved hemicellulose degradation (Emmanuel *et al*., 2018). *BcPG1* maintained high, relatively stable expression throughout the time course, whereas *BcPG2* was significantly induced from 1 to 3 dpi before decreasing at 4 and 7 dpi (**Fig. 5**). *BcG1* expression peaked at 1 dpi and progressively decreased throughout the infection time course. The early expression of *BcPG2* and *BcG1* overlapped with the initial detection of fungal structures, while the relatively stable expression of *BcPG1* extended across the period of increasing fungal colonization and lesion development.

We then investigated genes associated with fungal phytotoxicity and host cell death. *BcBOT1*, involved in botrydial biosynthesis (Siewers Verena *et al*., 2005), showed its highest expression at 1 dpi, followed by a progressive decline until 7 dpi. *BcNEP1* and *BcNEP2*, encoding members of the necrosis- and ethylene-inducing protein family (Schouten *et al*., 2008), displayed contrasting profiles: *BcNEP1* expression was highest during the early stages of infection and subsequently declined, whereas *BcNEP2* expression remained relatively stable throughout the time course. The early expression of *BcBOT1* and *BcNEP1* preceded the detection of dead plant cells by trypan blue staining at 3 dpi.

Finally, to examine fungal responses associated with oxidative stress, we analyzed *BcSOD1*, encoding a superoxide dismutase involved in the detoxification of superoxide radicals (Rolke *et al*., 2004). In contrast to the early expression peaks observed for *BcBOT1* and *BcNEP1, BcSOD1* expression increased progressively during the early stages of infection, reaching a maximum at 4 dpi before declining at 7 dpi. This increase followed the first detection of H₂O₂ accumulation by DAB staining at 2 dpi and coincided with the appearance of dead plant cells and the subsequent increase in fungal colonization. The temporal overlap is consistent with changes in the oxidative environment during infection.

Overall, the expression profiles of the nine genes varied over the course of infection and coincided temporally with changes in H₂O₂ accumulation, host cell death and lesion development (**Fig. 1** and **Fig. S2**). Several genes associated with fungal development, cell wall degradation and phytotoxicity showed early expression peaks, whereas *BcSOD1* peaked at 4 dpi and *BcBmp1* expression increased again at 7 dpi, when fungal structures and lesion area were more extensive.

## 4. Discussion

### 4.1. *B. cinere*a infection induces H₂O₂ accumulation and oxidative stress responses in pea leaves

Following inoculation with *B. cinerea*, fungal structures were detected within pea leaf tissues as early as 1 dpi using trypan blue staining (**Fig. S2**), indicating that fungal colonization begins before the appearance of visible disease symptoms. Necrotic lesions became visible from 3 dpi and progressively expanded over the following days (**Fig. 1 and 2**). This progression was accompanied by H₂O₂ accumulation, as revealed by DAB staining from 2 dpi (**Fig. 1b**). Notably, H₂O₂ accumulation preceded the detection of dead plant cells by trypan blue staining at 3 dpi, suggesting that changes in the oxidative status of infected tissues occur early during the interaction. In plants, H₂O₂ is an important signaling molecule involved in the regulation of defense responses, but excessive accumulation can also contribute to oxidative damage and cell death (Smirnoff & Arnaud, 2019). Its role during pathogen infection is therefore complex and depends on the pathogen lifestyle, and the timing and intensity of the oxidative response. In pea, ROS production, including H₂O₂ accumulation, has also been reported following infection by the obligate fungal pathogen *Erysiphe pisi* (Patel *et al*., 2017), consistent with our observations. However, because *B. cinerea* is a necrotrophic pathogen, H₂O₂ accumulation and associated host cell death may also contribute to disease development by providing nutrients released from damaged host tissues.

The DAB staining results were accompanied by significant upregulation of *PsOXII* at 2 dpi, whereas *PsAPX* showed only a tendency to increase (**Fig. 3a**). These genes encode class III and class I peroxidases, respectively, which are involved in ROS homeostasis and the regulation of H₂O₂ levels in plant cells (Fondevilla *et al*., 2011; Smirnoff & Arnaud, 2019). Increased expression of *PsOXII* and *PsAPX* has been reported in resistant pea cultivars compared with susceptible cultivars following infection with *P. pinodes* and *D. pinodella* (Joshi *et al*., 2022). A similar differential response has also been described in resistant and susceptible field pea during *Phoma koolunga* infection (Tran et al., 2018). In our pathosystem, however, the induction of *PsOXII* cannot be directly interpreted as evidence of an effective antioxidant or resistance response, particularly since H₂O₂ accumulation was accompanied by increasing fungal colonization and lesion development. Previous studies have shown that the oxidative burst and associated cell death induced by *B. cinerea* in *A. thaliana* do not necessarily restrict fungal growth. Indeed, ROS production can promote the development of necrotrophic pathogens by triggering host cell death, thereby facilitating pathogen colonization and nutrient acquisition from damaged tissues (Govrin & Levine, 2000). This is consistent with our observations, as fungal structures became increasingly abundant between 4 and 7 dpi despite the accumulation of H₂O₂ and the development of necrotic lesions.

We also investigated the expression patterns of several *B. cinerea* genes involved in host infection. Among these, two genes exhibited a peak of expression as early as 1 dpi, preceding both ROS accumulation and the onset of the plant cell death. *BcNEP1* encodes a necrosis and ethylene-inducing peptide 1-like proteins, which have been shown to trigger ROS accumulation during *A. thaliana*-*B. cinerea* interaction (Schouten *et al*., 2008). Likewise, *BcBOT1*, which encodes a cytochrome P450 monooxygenase involved in one of the final steps of botrydial biosynthesis, was also highly expressed at this early stage. Botrydial, a sesquiterpene phytotoxin, has been shown to induce ROS production in *B. cinerea* interacting with *A. thaliana*, tobacco, and tomato (Rossi *et al*., 2011; D’Ambrosio *et al*., 2018).

Importantly, the oxidative response observed during infection also involves the fungal pathogen. We therefore examined the expression profile of *BcSOD1*, which encodes a Cu/Zn superoxide dismutase, an enzyme involved in the detoxification of superoxide radicals (Rolke *et al*., 2004). Unlike the early transcript accumulation of *BcNEP1* and *BcBOT1*, discussed below in relation to fungal virulence, *BcSOD1* expression increased progressively and reached its highest level at 4 dpi (**Fig. 5**). This temporal pattern may reflect an adaptation of the fungus to the oxidative environment encountered during host colonization. Superoxide dismutases, including BcSOD1 in *B. cinerea*, contribute to oxidative stress tolerance by catalyzing the dismutation of superoxide radicals into H₂O₂ and molecular oxygen, thereby limiting intracellular superoxide accumulation (Fillinger & Elad, 2016). Accordingly, infection assays using a Δ*bcsod1* mutant have shown delayed disease development in *Arabidopsis*, bean, and tomato compared with the wild-type strain (López-Cruz *et al*., 2017). The transcriptional activation of *BcSOD1* during the progression of infection therefore suggests that fungal oxidative-stress management may contribute to successful colonization of pea tissues.

### 4.2. JA-related and PAL-dependent defense responses are associated with *B. cinerea* infection

In addition to oxidative responses, plant immunity involves several phytohormone-mediated signaling pathways that coordinate defense responses to pathogens (Robert-Seilaniantz *et al*., 2011). We therefore investigated the expression of pea genes associated with JA and SA biosynthesis. *PsOPR1*, encoding the pea homolog of 12-oxophytodienoate reductase (Fondevilla *et al*., 2011), was significantly induced during the intermediate stages of infection (**Fig. 3**). In *Arabidopsis*, this enzyme catalyzes a reduction step in the JA biosynthetic pathway, acting downstream of 12-oxophytodienoic acid (OPDA) (Biesgen & Weiler, 1999). The induction of *PsOPR1* is therefore consistent with a contribution of JA-related responses to the pea reaction to *B. cinerea* infection. This observation agrees with previous studies showing that JA signaling is induced in response to wounding and plays a major role in resistance to necrotrophic pathogens (Robert-Seilaniantz *et al*., 2011). In *Arabidopsis*, JA signaling contributes to resistance against *B. cinerea* through the induction of defense-related genes. Mutant with impaired *AtCOI1*-dependent JA signaling exhibit increased susceptibility to *B. cinerea* and reduced expression of defense genes, such as *AtPDF1.2, AtPR-3*, and *AtPR-4* (Thomma *et al*., 1998). More recently, *B. cinerea* was shown to induce the expression of the F-box protein *AtBFP1*, which represses JA catabolism and thereby affects JA homeostasis and plant resistance (Zhang *et al*., 2024). In pea, JA-mediated responses have also been reported following infestation by the pea aphid, *Acyrthosiphon pisum*, together with increased lipoxygenase activity and accumulation of JA and methyl jasmonate (Mai *et al*., 2014). Similarly, resistance to the oomycete *Aphanomyces euteiches* has been associated with enhanced expression of genes involved in JA biosynthesis in resistant pea lines (Pandit *et al*., 2025). Regarding SA-related responses, *PsPAL* expression was induced in our experimental condition whereas *PsICS* expression did not differ significantly between infected and mock-inoculated leaves. PAL catalyzes the conversion of L-phenylalanine into trans-cinnamic acid, thereby initiating the phenylpropanoid pathway (Dixon *et al*., 2002). In contrast, ICS catalyzes the conversion of chorismate into isochorismate. The contribution of the ICS-dependent pathway to SA biosynthesis has been extensively characterized in *A. thaliana*, where it plays a major role in pathogen-induced SA accumulation. However, the relative contribution of the ICS- and PAL-dependent pathways to SA biosynthesis varies among plant species (Oussou *et al*., 2026). The induction of *PsPAL* therefore points primarily to changes in phenylpropanoid metabolism, which may also contribute to SA production. Thus, the absence of significant *PsICS* induction does not rule out a contribution of the ICS pathway to SA production in pea, as the regulation of this pathway may also occur at the post-transcriptional or post-translational level, independently of changes in *PsICS* transcript abundance.

Although JA and SA signaling are often described as antagonistic, their interaction during plant–pathogen interactions is more complex and can involve coordinated responses (Zhang *et al*., 2017). In *A. thaliana*, both pathways have been shown to contribute to local resistance against *B. cinerea* (Ferrari *et al*., 2003). In particular, genetic analyses indicate that JA- and ethylene-mediated responses, together with SA accumulation, are involved in limiting disease development. Interestingly, inhibition of PAL activity, as well as expression of the *nahG* transgene, enhances disease symptoms, suggesting that PAL-dependent SA biosynthesis contributes to resistance against *B. cinerea*, whereas the ICS1-dependent pathway appears largely dispensable in this interaction.

Consistently, our findings suggest that JA-related responses, as indicated by *PsOPR1* induction, and changes in PAL-associated phenylpropanoid metabolism may contribute to the pea response to *B. cinerea*.

### 4.3. Activation of the phenylpropanoid and isoflavonoid pathway during the infection

In addition to the potential contribution of PAL-associated metabolism to SA production, the induction of *PsPAL* points to changes in the broader phenylpropanoid pathway during *B. cinerea* infection. This pathway gives rise to a wide range of specialized metabolites, involved in plant development and in response to pathogen attack, including flavonoids and phytoalexins (Dixon *et al*., 2002). Among these, phytoalexins are antimicrobial compounds that accumulate in response to pathogens and can contribute to limiting their growth. The phenylpropanoid pathway therefore represents an important source of defense-related metabolites, and its activation has also been associated with increased ROS accumulation during plant–pathogen interactions.

In this study, several genes associated with the phenylpropanoid pathway and isoflavonoid metabolism were induced following *B. cinerea* infection. *PsCHS3* was significantly upregulated from the early stages of infection. (**Fig. 3c**). CHS catalyzes the condensation of *p*-coumaroyl-CoA with malonyl-CoA to produce naringenin chalcone, the first rate-limiting step of flavonoid biosynthesis (Dixon *et al*., 2002). We also observed upregulation of *PsIFS* and *PsIFR*, encoding isoflavone synthase and isoflavone reductase, respectively. In legumes, IFS is a cytochrome P450 monooxygenase belonging to the CYP93C subfamily, that catalyzes the conversion of naringenin and liquiritigenin into their corresponding 2-hydroxyisoflavanone intermediates, which are subsequently converted by 2-hydroxyisoflavanone dehydratase (HID) into the isoflavone aglycones genistein and daidzein, respectively (Steele *et al*., 1999; Jung *et al*., 2000). IFR acts further downstream in isoflavonoid metabolism and contributes to the biosynthesis of glyceollins from daidzeinn (Cheng *et al*., 2015). Although the involvement of the phenylpropanoid pathway in pea responses to *B. cinerea* infection remains poorly documented, its induction has been reported following infection by other pathogens. Increased expression of *PsCHS3, PsIFS*, and *PsIFR* has been observed following infection by the fungal pathogens *P. pinodes, D. pinodella, E. pisi*, as well as the oomycete *A. euteiches* (Fondevilla *et al*., 2011, 2014; Joshi *et al*., 2022). In pea, the phenylpropanoid pathway feeds into isoflavonoid biosynthesis, which leads to the production of antimicrobial phytoalexins, notably pisatin, the major phytoalexin in this species, and maackiain (Ahuja *et al*., 2012; Tahir *et al*., 2026). Pisatin contributes to resistance against several fungal pathogens, including *P. pinodes, Ascochyta koolunga*, and *Nectria* (Wu Qindong & VanEtten Hans D., 2004; Fondevilla *et al*., 2011; Tran et al., 2018).

The induction of *PsCHS3, PsIFS* and *PsIFR* indicates transcriptional activation of the isoflavonoid biosynthetic pathway during *B. cinerea* infection. This response may reflect the activation of phytoalexin-related defense mechanisms in pea in response to fungal challenge. However, further analyses of isoflavonoid and phytoalexin accumulation will be required to determine whether these transcriptional responses translate into increased metabolite production and whether they contribute to differences in resistance among pea varieties.

### 4.4. PR protein and defensin genes are activated in pea defense responses

Plants also produce pathogenesis-related (PR) proteins in response to pathogen infection, many of which possess antimicrobial properties (van Loon *et al*., 2006). In this study, *PsPR10*, encoding a member the PR10 protein family, showed a transient increase in expression at 2 dpi, whereas *PsDRR230* expression was induced and remained elevated during the subsequent stages of infection (**Fig. 3d**). In contrast, *PsChitinase* expression did not differ significantly between infected and mock-inoculated leaves. *PR10* proteins are expressed in response to a broad range of biotic and abiotic stresses. In pea, *PsPR10* induction has previously been reported following infection by *Fusarium solani, Pseudomonas syringae*, and *D. pinodes* (Fristensky *et al*., 1985; Daniels *et al*., 1987; Fondevilla *et al*., 2014). *PsDRR230* encodes a cysteine-rich protein belonging to the plant defensin family (Lai *et al*., 2002). This gene was initially characterized in pea following its induction in response to *Fusarium solani* infection (Chiang & Hadwiger, 1991). Subsequent studies reported its induction in response to *Mycosphaerella pinodes* infection and higher constitutive expression in the resistant pea genotype P665 than in the susceptible cultivar Messire (Fondevilla *et al*., 2011). The potential involvement of defensins in the pea-*B. cinerea* interaction is supported by findings in other plant species. In *A. thaliana, B. cinerea* infection induces the expression of the defensin gene *PDF1.2*, whose encoded protein also exhibits direct antifungal activity against the pathogen (Manners *et al*., 1998). Similarly, the *Medicago truncatula* defensins MtDef have been shown to display antifungal activity against *B. cinerea* (Kalunke *et al*., 2025). These findings support a potential role for defensins in plant defense against *B. cinerea*, although the antifungal activity and contribution of *PsDRR230* to pea defense remain to be established. Plant chitinases are PR proteins involved in antifungal defense through the hydrolysis of chitin, a major component of fungal cell walls. Their expression can be induced during infection by *B. cinerea*, as reported in several plant species (van Loon *et al*., 2006). The absence of significant *PsChitinase* induction suggests that this particular gene is not transcriptionally responsive under the conditions and time points examined, rather than excluding a possible role for chitinases in pea defense.

Together, these findings highlight the contribution of PR proteins and defensins to plant defense against fungal pathogens and support their potential involvement in the pea-*B. cinerea* interaction.

### 4.5. Temporal regulation of fungal genes associated with virulence during infection

The expression profiles of nine *selected B. cinerea* genes provide insight into the temporal regulation of fungal processes (**Fig. 5**), and, when considered alongside the cytological changes observed by DAB and trypan blue staining, help establish a temporal framework for examining fungal colonization and the associated responses of pea tissues.

Several genes associated with fungal development and early infection showed high expression during the initial stages of colonization. *BcBmp1*, encoding a mitogen-activated protein kinase involved in fungal development and pathogenicity, with its deletion resulting in impaired penetration of host tissues and delayed infection (Zheng *et al*., 2000; Schamber *et al*., 2010), showed an early expression peak, followed by a decline and a subsequent increase. Similarly, *BcFRT1*, encoding a fructose transporter associated with fructose-induced conidial germination (Doehlemann *et al*., 2005), displayed high expression during the early stages of infection before progressively declining. These profiles coincided with the initial detection of fungal structures, consistent with the establishment of fungal colonization.

The expression of genes encoding cell wall-degrading enzymes also varied during infection. *BcPG1*, encoding an endopolygalacturonase involved in pectin degradation, maintained relatively high and stable expression throughout the time course, whereas *BcPG2* was significantly induced during the early stages of infection before declining. *BcG1*, encoding a xylanase associated with hemicellulose degradation, also showed an early expression peak followed by a progressive decrease (Poinssot *et al*., 2003). These expression patterns are consistent with the importance of cell wall degradation during fungal colonization. Previous studies have shown that *BcG1, BcPG1* and *BcPG2* contribute to *B. cinerea* pathogenicity, with mutations in these genes resulting in reduced virulence (ten Have *et al*., 1998; Gronover *et al*., 2001). The early induction of *BcPG2* and BcG1 may be associated with the initial establishment of fungal colonization, whereas the sustained expression of *BcPG1* extends across the period of increasing fungal growth and lesion development.

We also examined genes associated with fungal phytotoxicity and host tissue damage. *BcBOT1*, encoding a cytochrome P450 monooxygenase involved in botrydial biosynthesis (Siewers Verena *et al*., 2005), showed high early expression followed by a progressive decline. Similarly, *BcNEP1*, encoding a member of the necrosis- and ethylene-inducing protein family (Schouten *et al*., 2008), displayed high early expression before decreasing, whereas *BcNEP2* expression remained relatively stable throughout the infection time course. Notably, the early expression of *BcBOT1* and *BcNEP1* preceded the detection of dead plant cells by trypan blue staining (**Fig. 1c**). In parallel, DAB staining revealed H₂O₂ accumulation before the detection of dead plant cells, suggesting that changes in the oxidative status of infected tissues preceded detectable host cell death (**Fig. 1b**). This temporal sequence is compatible with a potential contribution of botrydial-associated processes and NEP proteins to the early development of host tissue damage. Indeed, botrydial has been shown to induce ROS production in *Arabidopsis*, tobacco and tomato cells (Rossi *et al*., 2011; D’Ambrosio *et al*., 2018), while NEP proteins can trigger ROS accumulation and cell death (Qutob *et al*., 2006).

We further examined the expression profiles of *BcBOT1, BcNEP1* and *BcNEP2* in relation to the cytological changes observed in infected pea tissues. While *BcBOT1* and *BcNEP1* displayed high expression at the onset of infection followed by a progressive decline, *BcNEP2* expression remained relatively stable throughout the infection time course. Notably, the early expression of *BcBOT1* and *BcNEP1* preceded the detection of dead plant cells by trypan blue staining. Similarly, DAB staining revealed H₂O₂ accumulation before detectable cell death. These observations indicate that the expression of fungal virulence-associated genes and the oxidative response of pea tissues occur before the onset of detectable host cell death. This temporal relationship is consistent with a potential contribution of botrydial-associated processes and NEP proteins to the early events leading to tissue damage.

The renewed increase in *BcBmp1* expression during advanced infection coincided with more extensive fungal colonization, stronger DAB staining and a larger necrotic area. This association may reflect changes in fungal development or pathogenic activity during later stages of infection. Meanwhile, the comparatively stable expression of *BcPG1* and *BcNEP2* indicates that not all fungal genes followed the same expression pattern during colonization, suggesting that different virulence-associated processes are regulated throughout infection. These observations support the interpretation that fungal transcriptional responses and host tissue changes evolve concurrently during infection.

### 4.6. *PsSTP13*.1 and *PsCWINV1*.3 are candidate components of sugar-related responses during infection

Carbon partitioning plays an important role in plant-pathogen interactions, as pathogens rely on host-derived sugars for their growth and development. Sugar transporters, including sucrose transporters (SUT), monosaccharide transporters (MST) and SWEET transporters, regulate sugar distribution between plant cells and the apoplast, potentially influencing sugar availability at the plant–pathogen interface (Liu *et al*., 2022; Chen *et al*., 2024).

We first examined genes potentially involved in sucrose transport and long-distance carbon allocation. *PsSUT1.1*, a homolog of *AtSUC2* putatively involved in phloem loading and source-to-sink sucrose transport (Doidy *et al*., 2019), showed relatively high expression in pea leaves but was not significantly regulated by *B. cinerea* infection (**Fig. 4**). Similarly, *PsSWEET15.1*, a homolog of *AtSWEET15* encoding a sucrose facilitator, showed no significant transcriptional response to fungal infection. Although SWEET15 members have been implicated in apoplastic sucrose availability during biotic interactions (Khadgi *et al*., 2025; Hartenstein *et al*., 2026), our results do not indicate a major transcriptional contribution of these genes to the pea response under our experimental conditions.

In contrast, *PsSTP13.1*, encoding a putative hexose-specific H⁺ symporter, displayed two distinct expression peaks during infection (**Fig. 4**). STP13-like transporters have been implicated in plant defense across several species (Chen *et al*., 2024). In Arabidopsis, *AtSTP13* is induced by *B. cinerea* and *Pseudomonas syringae*, and its overexpression enhances glucose uptake and resistance to *B. cinerea* (Lemonnier *et al*., 2014; Yamada *et al*., 2016). Consistent with these findings, we previously showed that overexpression of the grapevine transporter *VvHT5* restores basal resistance to *B. cinerea* in Arabidopsis *atstp13* mutants (Monnereau *et al*., 2025). Evidence for a similar role in legumes comes from *M. truncatula*, where silencing of *MtSTP13.1* increases susceptibility to powdery mildew, and from pea, where the G144R variant has been associated with enhanced tolerance (Gupta *et al*., 2021). Moreover, non-functional *STP13* variants in wheat and barley have been associated with resistance to fungal pathogens (Moore *et al*., 2015; Milne *et al*., 2019; Skoppek *et al*., 2022).

We also observed coordinated expression of *PsSTP13.1* and *PsCWINV1.3*, a pea homolog of the cell wall invertase *AtCWINV1* (Veillet *et al*., 2016). Although both *PsCWINV1.3* and *PsCWINV1.4* are related to *AtCWINV1, PsCWINV1.3* is phylogenetically closer to soybean *GmCWI4*, which is induced following *F. solani* infection (Su *et al*., 2018; Morin *et al*., 2022a). *. Consistently, in Arabidopsis, the expression of AtCWINV1 and AtSTP13 is coordinated during B. cinerea infection (Veillet et al., 2017).* The two expression peaks of *PsSTP13.1* and *PsCWINV1.3* may reflect distinct phases of the infection process. The early induction coincides with H₂O₂ accumulation and the activation of several defense-related genes, whereas the later increase occurs alongside more extensive lesion development and fungal colonization. *Cell wall invertases hydrolyze sucrose into glucose and fructose in the apoplast, while STP13 transporters mediate hexose uptake into plant cells. The coordinated activity of these proteins may therefore contribute to regulating sugar availability at the plant–pathogen interface while ensuring hexose uptake by plant cells to fuel metabolic processes associated with defense responses. In addition, AtSTP13 expression is associated with programmed cell death and senescence, suggesting that this transporter may also contribute to hexose uptake in damaged or senescing tissues* (Norholm *et al*., 2006).

Overall, our results identify *PsSTP13.1* and *PsCWINV1.3* as candidate components of the pea response to *B. cinerea*. Their coordinated expression and the evidence from other plant species support further investigation of their functional contribution to disease resistance. Recent advances in CRISPR-Cas9 technology provide opportunities to characterize these genes in pea and investigate their potential contribution to resistance breeding (Soulard *et al*., 2025).

### 4.7. Conclusion

This study establishes a reproducible detached-leaf pathosystem to investigate the interaction between *Pisum sativum* and the necrotrophic fungus *Botrytis cinerea*. Taken together, our results provide an overview of the molecular and metabolic responses of pea to *B. cinerea* infection. Based on these observations, we propose a model integrating the main responses identified in this study (**Fig. 6**). This model summarizes the transcriptional and physiological changes observed during infection and illustrates potential interactions between defense responses and carbohydrate metabolism. Disease development was associated with early H₂O₂ accumulation, followed by progressive lesion expansion and fungal colonization. Transcriptional analyses revealed changes in the expression of pea genes associated with oxidative stress responses, jasmonate-related signaling, phenylpropanoid and isoflavonoid metabolism, and pathogenesis-related proteins. In parallel, the expression profiles of fungal genes involved in infection, cell wall degradation, phytotoxin biosynthesis and oxidative stress responses varied throughout the infection time course. Notably, *PsSTP13.1* and *PsCWINV1.3* displayed expression patterns consistent with a potential involvement of sugar transport and metabolism in the plant response to infection. Although the functional contribution of these genes remains to be established, these findings provide a basis for further investigation of carbon allocation and defense mechanisms in the pea-*B. cinerea* interaction.

**Figure 6.**
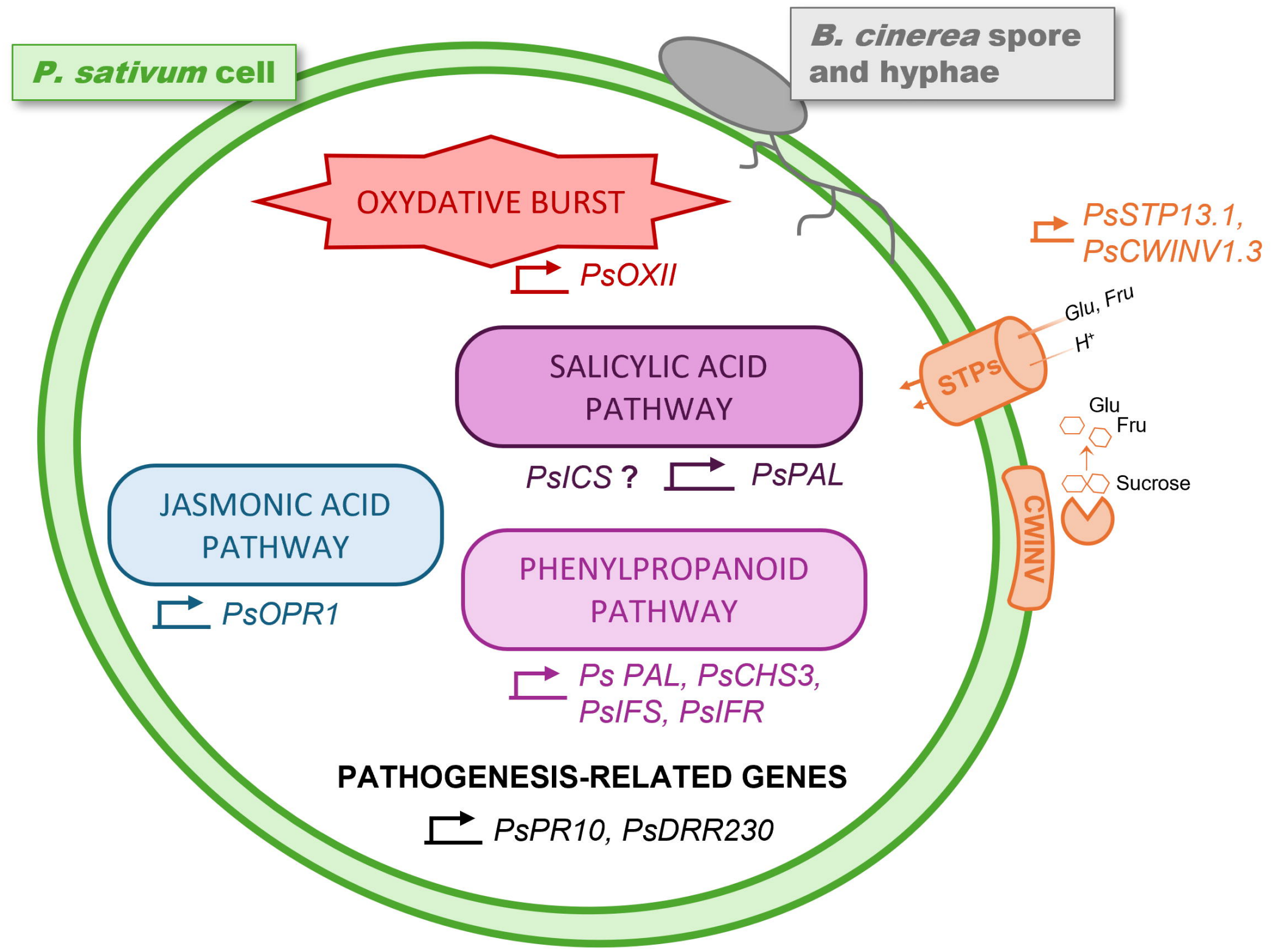
Proposed model of the molecular and metabolic responses of *P. sativum* to *B. cinerea* infection. Infection triggers an oxidative burst, associated with H₂O₂ accumulation and increased *PsOXII* expression. This response is accompanied by the activation of defense-related pathways, including jasmonic acid (JA) signaling, as indicated by *PsOPR1* induction, and salicylic acid (SA)-related responses, associated with increased *PsPAL* expression. The expression patterns of *PsPAL* and *PsICS* suggest a potentially greater contribution of the PAL-dependent route to SA biosynthesis under the conditions investigated. Activation of the phenylpropanoid pathway is reflected by the increased expression of *PsCHS3, PsIFS* and *PsIFR*. The induction of pathogenesis-related genes, including *PsPR10* and the defensin-encoding gene *PsDRR230*, further supports the establishment of a defense response. In parallel, the increased expression of *PsSTP13.1* and *PsCWINV1.3* points to changes in sugar transport and metabolism at the plant–pathogen interface. The coordinated activity of cell wall invertases and hexose transporters may contribute to regulating extracellular sugar availability while supplying hexoses to plant cells to support defense-associated metabolic processes. The model summarizes the responses observed following *B. cinerea* infection and highlights potential interactions between defense signaling, antimicrobial responses and carbon metabolism.

## Author contributions

**Lisa Couturier**: investigation, methodology, formal analysis, writing—original draft. **Caroline Artault:** Investigation, methodology. **Manon Gmyr**: Investigation. **Nathalie Pourtau**: Conceptualization; formal analysis; methodology; supervision; writing—review and editing. **Sylvain La Camera**: Conceptualization; formal analysis; methodology; supervision; writing—review and editing. **Joan Doidy**: Conceptualization; formal analysis; methodology; supervision; writing—original draft.

## Acknowledgements

This work was supported by the University of Poitiers, the Centre National de la Recherche Scientifique and by a doctoral grant from Ministère de l’Enseignement Supérieur et de la Recherche awarded to LC. We thank M. Vicré (Université de Rouen Normandie) and O. Lamotte (CNRS) for their fruitful scientific discussions during committee meetings. We thank Vincent Lebeurre, Benoît Porcheron and Cécile Gaillard for their technical assistance, and all members of the SEVE team (EBI, University of Poitiers) for their contributions.

## Supplementary data

**Supplementary Figure S1. Experimental design for establishing the *P. sativum*–*B. cinerea* pathosystem.** Twenty-day-old detached pea leaves were placed on trays lined with water-saturated paper sheets. *B. cinerea*-colonized PDA (potato dextrose agar) plugs were placed on the abaxial surface of the leaves. Control leaves were mock-inoculated with sterile PDA plugs (Mock). Samples were collected at 1, 2, 3, 4 and 7 days post-inoculation (dpi).

**Supplementary Figure S2. Progression of *B. cinerea* infection in pea stipules.** Representative microscopy images showing fungal development at ×400 magnification from 1 to 7 days post-inoculation (dpi).

**Supplementary Table S1: List of primer sequences for quantifying gene expression.**

