## Supplementary figures and images for "Temporal characterization of the pea–*Botrytis cinerea* interaction reveals coordinated transcriptional responses associated with plant defense and sugar metabolism"

### Figure S1

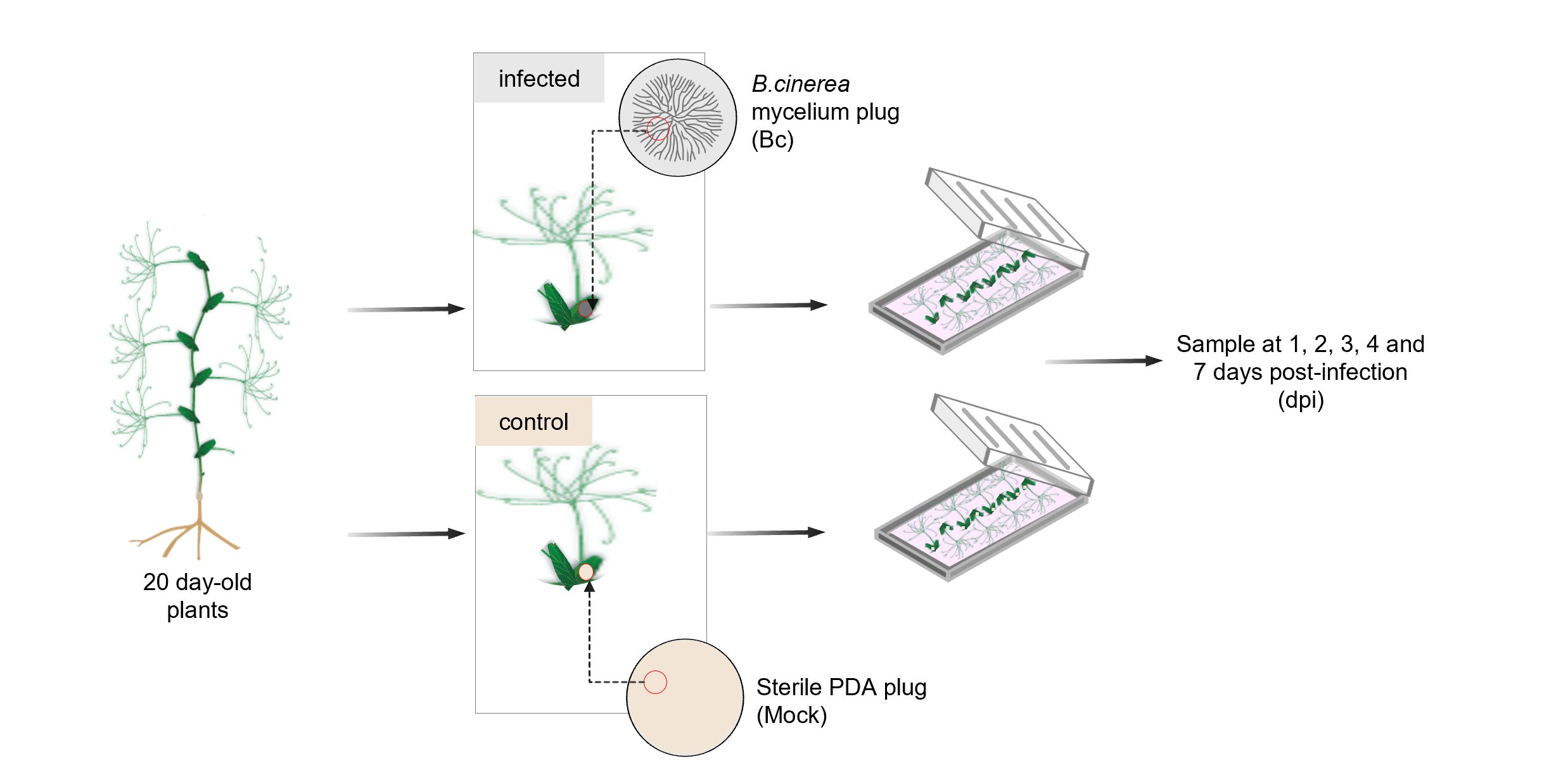

### Figure S2

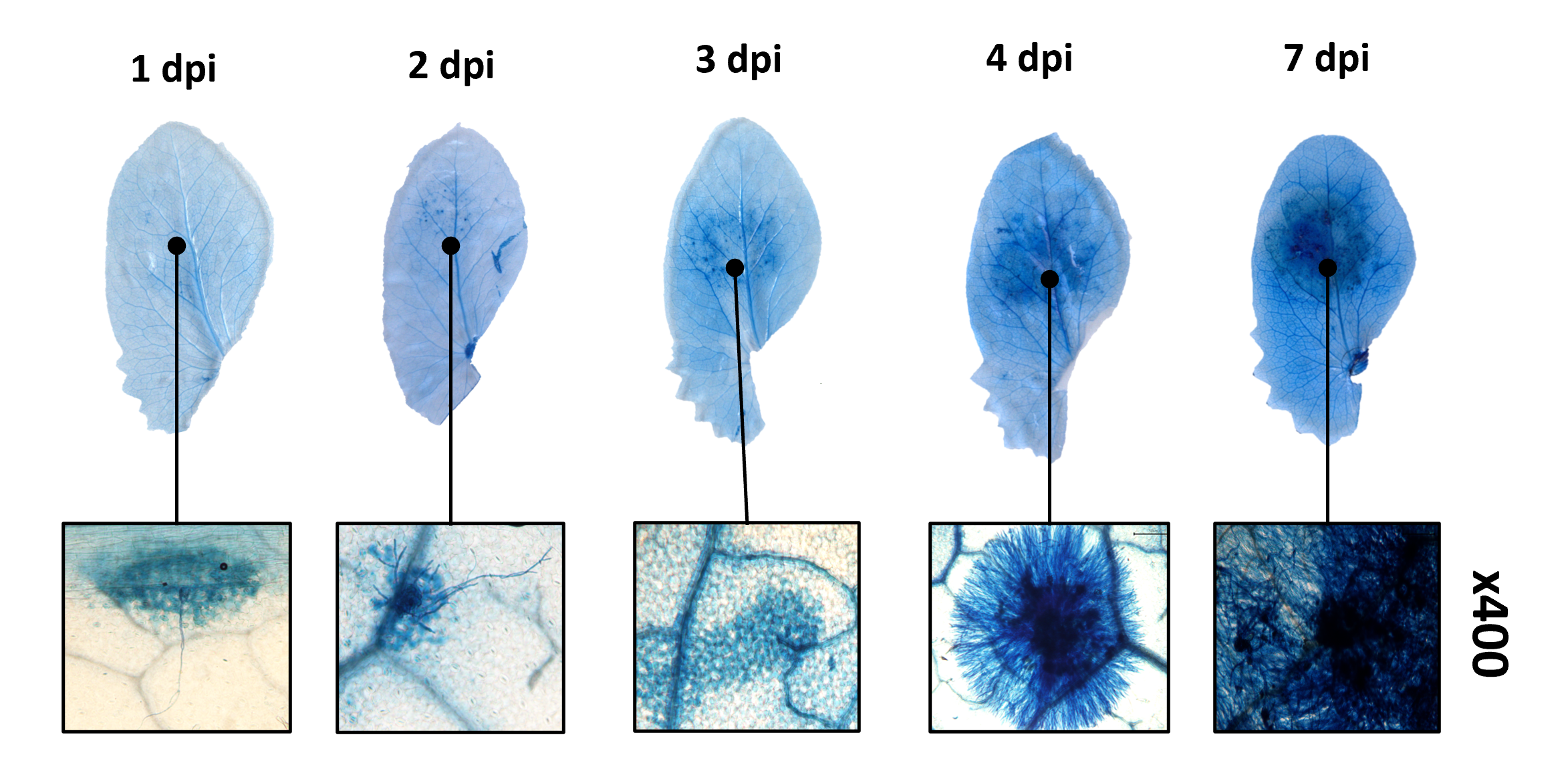
